# GramMorph, a Hybrid Convolutional-Transformer Model for Gram Stain Classification of Positive Blood Cultures

**DOI:** 10.64898/2026.12.11.773165

**Authors:** William Roach, Christopher Lawrence, Magnus Rattray, Sokratia Georgaka, Victoria McCune

## Abstract

Gram staining of positive blood cultures (PBCs) provides the first actionable result to the clinician in a bloodstream infection (BSI), but it is manual, subjective, and experience-dependent. To combine the local feature extraction of convolutional neural networks (CNN) with the global context of vision transformers (ViT), we developed GramMorph, a hybrid model that fuses features from a CNN (ConvNeXt) and a pathology-pretrained ViT (UNI). GramMorph was trained and evaluated on 10,995 Gram-stain images of PBCs from a single UK National Health Service laboratory, covering five morphology classes: Gram-negative rods, Gram-positive cocci in chains and in clusters, Gram-positive rods, and yeasts. It was compared with ConvNeXt and UNI on identical partitions.

On a held-out test set, GramMorph achieved the highest macro F1 score (0.857; 95% confidence interval [CI], 0.804 to 0.901) and accuracy (0.953), compared with 0.802 and 0.935 for ConvNeXt and 0.795 and 0.922 for UNI. On an external public dataset, prepared using a different counterstain and automated staining, all three models performed suboptimally. Adding 749 external patches to training increased GramMorph’s external macro F1 to 0.601, exceeding ConvNeXt (0.435) and UNI (0.482), without reducing internal performance. Feature-level fusion improved Gram-stain classification, but strong internal performance did not ensure generalisability across laboratories. Limited site-specific adaptation substantially improved external performance, supporting local validation before diagnostic deployment. GramMorph offers the opportunity to improve the consistency and reliability, while also reducing the workload demand on laboratories during PBC Gram stain analysis.

**IMPORTANCE:** Gram staining of positive blood cultures provides an early indication of the organism causing bloodstream infection. However, interpretation of Gram stains requires expertise and is subject to inter-operator variability. This study demonstrates that combining convolutional and transformer-based image analysis improves classification of bacterial and yeast morphology compared with the standalone variants. However, strong performance on one laboratory’s dataset did not confer reliable classification of images from another. Incorporating a small number of labelled external images substantially improved external performance. These findings demonstrate both the potential of complementary hybrid architectures for image analysis and the importance of local validation and adaptation before clinical deployment. GramMorph provides the foundation for hybrid model analysis of PBC Gram stains to improve the consistency and reliability of the results delivered while helping diagnostic laboratories meet the increasing demand.

## 1 INTRODUCTION

Sepsis remains a major global health challenge, accounting for significant morbidity and mortality despite advances in critical care and antimicrobial therapy [1]. Recognition and timely administration of antimicrobials are strongly associated with improved patient outcomes, with delays significantly increasing mortality [2, 3, 4]. Blood cultures remain the gold standard investigation for bloodstream infection (BSI) [5]. Following incubation and detection of growth, Gram staining of positive blood cultures (PBCs) provides the earliest clinically actionable result to direct antimicrobial choice, often several hours before organism identification and antimicrobial susceptibility testing are available [6, 7]. This provisional result guides empirical prescribing or the escalation of antimicrobials.

Gram-stain interpretation remains labour-intensive, manual, and reliant upon the experience and expertise of laboratory scientists and clinical microbiologists [8, 9]. Accurate interpretation relies on recognising cellular morphology, arrangement patterns, Gram-reaction, and on distinguishing organisms from staining artefacts (Figure 1) [10, 9]. This leaves Gram-stain interpretation subject to inter-operator discrepancies at a rate of 1–4% [11, 12, 9, 13]. Increased demands on microbiology services, accompanied by growing financial and workforce pressure, have driven interest in applying artificial intelligence (AI) to standardise Gram-stain interpretation and support laboratory scientists, using both patch and whole-slide images [14, 15, 16].

**Figure 1:**
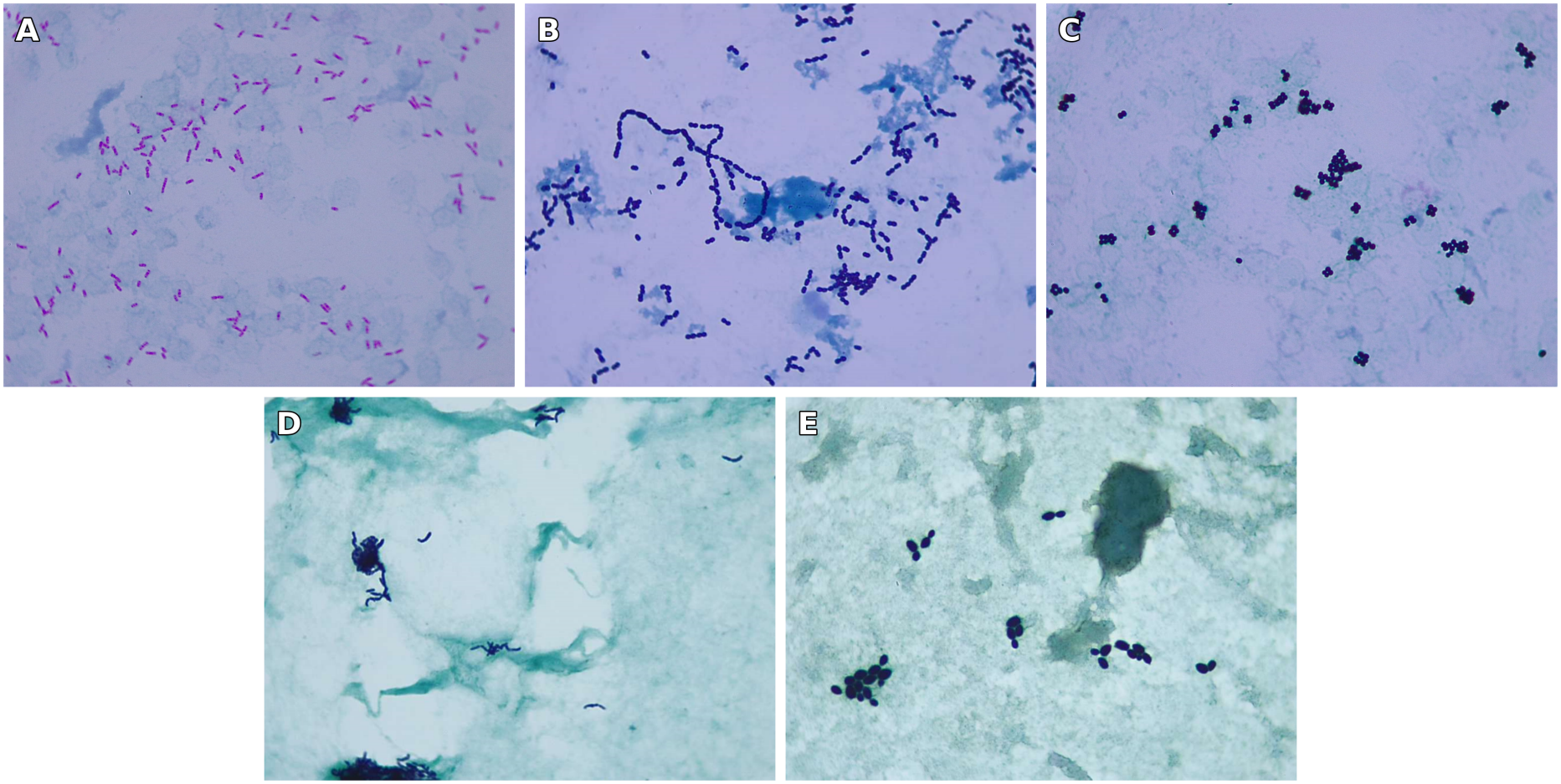
Representative Gram-stain images from the internal dataset, presenting the five morphology classes: (A) Gram-negative rods, (B) Gram-positive cocci in chains, (C) Gram-positive cocci in clusters, (D) Gram-positive rods, and (E) yeasts. Slides were stained by hand using Sandiford’s counterstain and imaged at *×*100 oil-immersion magnification.

Advances in deep learning have transformed computer vision for image classification. Convolutional neural networks (CNNs) have dominated medical image analysis with the ability to learn hierarchical spatial features directly from image data [17, 18, 19]. Architectures such as AlexNet [20], DenseNet [21] and VGGNet [22] have demonstrated advancements in the performance of image classification and have subsequently been adopted across medical imaging applications, including image segmentation [17, 23], tumour detection [24], and histopathological analysis [23, 25]. Within microbiology, CNNs have been applied to tuberculosis microscopy [26], parasitology [27], fungal identification [28], and bacterial colony classification [29] with strong diagnostic performance. CNNs applied to PBC Gram stains have demonstrated high classification accuracy, underscoring the feasibility of using AI-assisted microscopy analysis within diagnostic workflows [16, 30].

Vision transformers (ViTs) are an alternative deep-learning architecture for image analysis that divide an image into patches and use self-attention mechanisms to model relationships across the entire image [31, 32]. This ability to capture long-range contextual information may be advantageous in microscopy, where diagnostically relevant features are distributed across the field of view [33, 34]. ViTs have shown strong classification performance across radiology [35], histopathology [36], and dermatology [37]. More recently, pathology foundation models such as UNI have extended this approach by pretraining transformer architectures on large collections of histopathology images, enabling transfer learning of visual representations to downstream tasks with limited task-specific data [38]. In microbiology, ViTs have been applied to Gram-stain morphology classification, with lightweight transformer architectures outperforming CNNs [39], and a histopathology-pretrained transformer has also been used to classify whole-slide images (WSI) of PBCs [14].

Each architecture provides strengths and limitations. CNNs have strong inductive biases, improved efficiency, and lower computational requirements, making them better suited to smaller datasets [33, 34]. ViTs demonstrate superior contextual feature learning and scalability but require larger datasets and computational resources [39, 40]. Hybrid architectures combine the local feature extraction of CNNs with the global contextual modelling of transformers [33, 34]. However, few studies have applied these architectures in microbiology, and feature-level fusion of convolutional and transformer encoders has not, to our knowledge, been evaluated on Gram-stain classification.

To exploit these complementary strengths, this study developed GramMorph, a hybrid model that fuses image features from a CNN (ConvNeXt) and a pathology-pretrained ViT (UNI) for Gram-stain classification of PBCs (Figure 2). GramMorph was trained and evaluated on a single-centre dataset comprising five Gram-stain morphology classes (Figure 1) and benchmarked against its component architectures on the same data. This study assessed overall and per-class performance, characterised patterns of misclassification, and evaluated generalisability to an independent external dataset from another laboratory. It further examined whether limited site-specific adaptation could improve performance.

**Figure 2:**
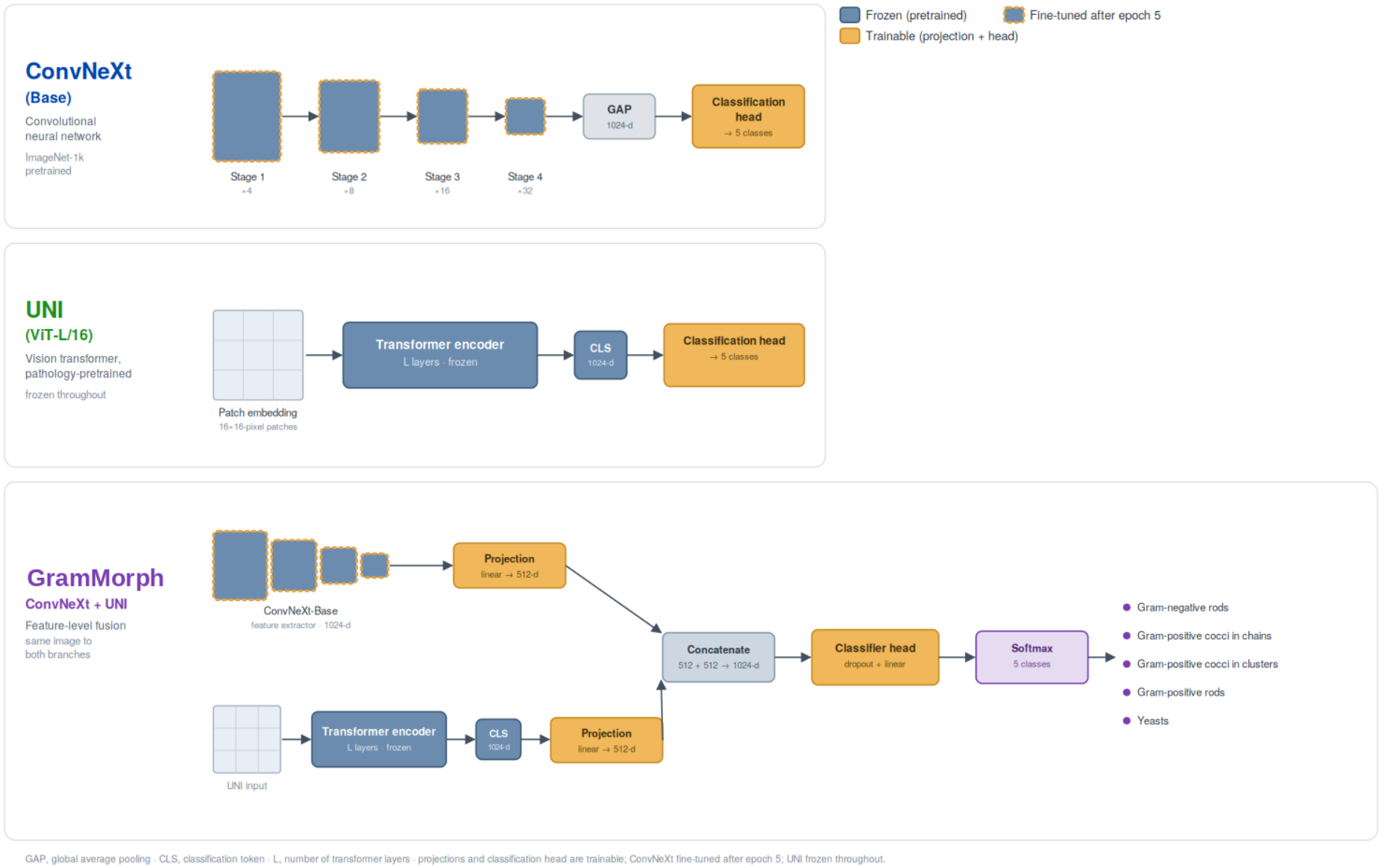
Overview of the three model architectures. The ConvNeXt-Base convolutional network (top); the UNI ViT-L/16 pathology transformer (middle); and GramMorph (bottom).

## 2 MATERIALS AND METHODS

### 2.1 Datasets

Blood cultures collected during routine clinical care between 2022 and 2026 were incubated on the BACT/ALERT automated microbial detection system (bioMérieux, Marcy-l’Étoile, France) in the microbiology laboratory at University Hospitals Tees Pathology, Middlesbrough, United Kingdom. Blood culture bottles signalling as positive were processed for Gram staining, subculture, and organism identification using Matrix-Assisted Laser Desorption/Ionisation Time-of-Flight (MALDI-ToF, Bruker). Gram staining was performed using a Sandiford’s counterstain procedure. Gram slides were examined at ×100 oil-immersion magnification and images were acquired at a resolution of 1,600 × 1,200 pixels using a Leica DM750 microscope with an integrated ICC50 W camera (Leica Microsystems, Wetzlar, Germany).

Images were then extracted from the laboratory image archive, linked to the corresponding final organism identification, and then anonymised. Images were excluded if they could not be linked reliably to a PBC episode, lacked a definitive final organism identification, originated from a specimen other than blood culture, or lacked sufficient metadata for linkage. Images from paediatric blood culture bottles, polymicrobial cultures, and insufficiently represented morphology categories were excluded. Of the 12,064 images available for linkage, 1,068 were excluded because they did not correspond to one of the five study classes. One additional image, allocated to the validation subset, could not be decoded (see Training).

The final internal dataset of 10,995 images was assigned to five morphology classes: Gram-positive cocci in chains (GPC-Ch), Gram-negative rods (GNR), Gram-positive cocci in clusters (GPC-Cl), Gram-positive rods (GPR), and yeasts (Table 1).

**Table 1:**
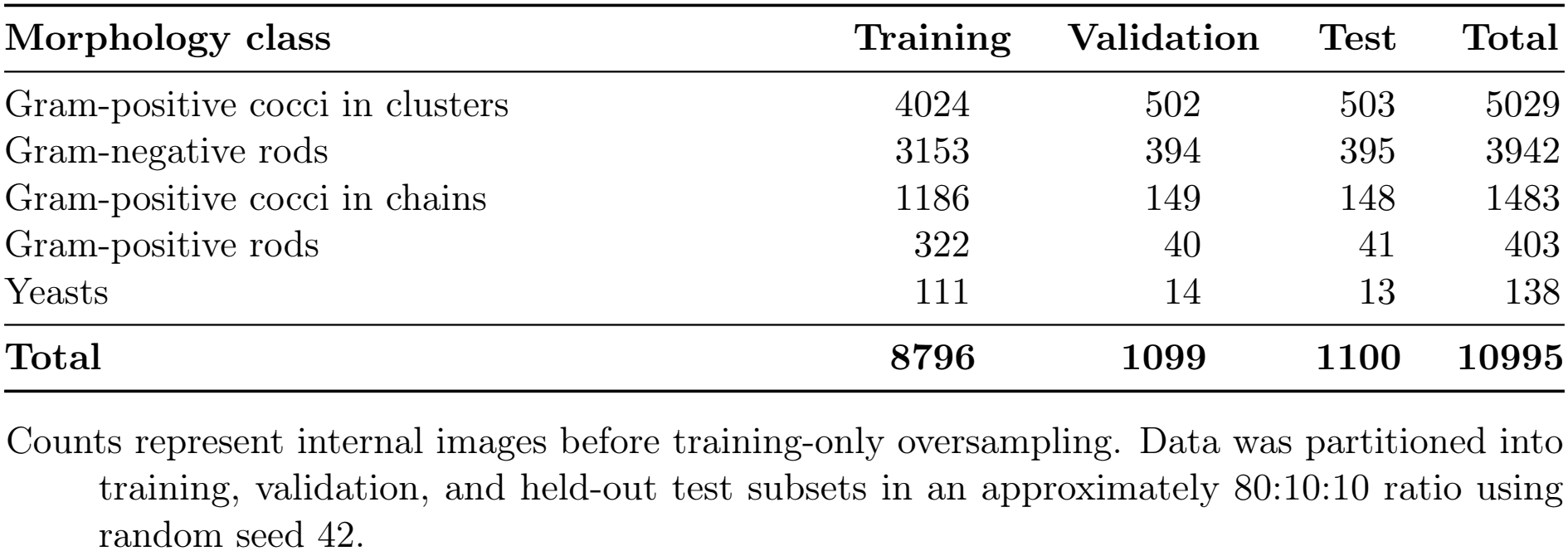
Class distribution and partitioning of the internal Gram-stain image dataset.

| **Morphology class** | **Training** | **Validation** | **Test** | **Total** |
|---|---|---|---|---|
| Gram-positive cocci in clusters | 4024 | 502 | 503 | 5029 |
| Gram-negative rods | 3153 | 394 | 395 | 3942 |
| Gram-positive cocci in chains | 1186 | 149 | 148 | 1483 |
| Gram-positive rods | 322 | 40 | 41 | 403 |
| Yeasts | 111 | 14 | 13 | 138 |
| **Total** | **8796** | **1099** | **1100** | **10995** |

Counts represent internal images before training-only oversampling. Data was partitioned into training, validation, and held-out test subsets in an approximately 80:10:10 ratio using random seed 42.

Excludes one undecodable validation image.

A publicly available external PBC Gram-stain dataset was used to assess performance under domain shift [41]. External labels were harmonised with the five internal morphology classes using the same organism-to-morphology mapping. The external dataset distribution is presented in Table 2.

**Table 2:** Class distribution and partitioning of the external Gram-stain dataset.

| **Morphology class** | **Full** | **10%** | **15%** | **20%** | **Locked test** |
|---|---|---|---|---|---|
| Gram-negative rods | 3727 | 373 | 560 | 745 | 2982 |
| Gram-positive cocci in chains | 2010 | 201 | 306 | 402 | 1608 |
| Gram-positive cocci in clusters | 459 | 46 | 71 | 92 | 367 |
| Gram-positive rods | 1132 | 113 | 170 | 226 | 906 |
| Yeasts | 157 | 16 | 24 | 31 | 126 |
| **Total patches** | **7485** | **749** | **1131** | **1496** | **5989** |
| **Source images** | **495** | **49** | **56** | **66** | **429** |

Adaptation subsets targeted 10%, 15%, and 20% of the available patches from each morphology class and were nested, such that the 10% subset is contained within the 15% subset, which is contained within the 20% subset.

### 2.2 Image preprocessing and data partitioning

Internal images were full microscope fields. The external dataset consisted of whole microscopy images of 5,472 × 3,648 pixels, from which classification patches were generated by extracting a 640 × 640-pixel square region centred on each annotation. Patches derived from the same source image were tracked by a source-image identifier.

A single transformation pipeline was applied to both image sources. They were resized so that the shorter edge measured 320 pixels, preserving the aspect ratio, and subsequently cropped centrally to 320 × 320 pixels. For the internal images this retained the central square region of the field.

During training, images were randomly flipped horizontally with a probability of 0.5 and rotated by an angle sampled uniformly between *−*10^*°*^ and +10^*°*^. Colour augmentation varied brightness and contrast by up to 20%, saturation by up to 25%, and hue by up to 0.04. Images were converted to tensors and normalised using channel-wise means of 0.485, 0.456, and 0.406 and standard deviations of 0.229, 0.224, and 0.225 for the red, green, and blue channels, respectively. Validation and test images underwent deterministic resizing and centre cropping, tensor conversion, and normalisation without random augmentation. Identical input dimensions and transformation pipelines were used for the ConvNeXt, UNI, and GramMorph architectures.

The internal dataset was divided into training, validation, and held-out test subsets in an 80:10:10 ratio using class-stratified sampling with a fixed random seed of 42. The same partitions were used for all architectures; the validation subset was used for checkpoint selection based on macro F1 score, and the test subset was reserved for final evaluation. Targeted oversampling of yeast images was applied to the training subset only, increasing the class from 111 to 200 sampled training rows.

The external dataset was partitioned into adaptation and locked test subsets using the source-image identifier. The adaptation subset was selected to approximate 10% of each morphology class while preserving complete source-image groups. Adaptation subsets were generated at 10%, 15%, and 20% of each morphology class. These contained 749, 1,131, and 1,496 patches from 49, 56, and 66 source images respectively, each subset contained within the next. The locked external test set was the complement of the largest subset; this comprised 5,989 patches from 429 source images, and was identical for every adaptation fraction.

### 2.3 Model development

#### 2.3.1 Architectures

All three architectures produced logits over the five morphology classes and used an identical classification-head design: layer normalisation, linear projection to 512 dimensions, Gaussian error linear unit (GELU) activation, dropout (p = 0.3), and a final linear layer with five outputs. The convolutional model used a ConvNeXt-Base encoder initialised with ImageNet-1k pretrained weights (torchvision, ConvNeXt_Base_Weights.IMAGENET1K_V1). The original classification layer was removed; the convolutional feature stack was followed by adaptive average pooling to yield a 1,024-dimensional representation and the five-class classification head described above. The backbone was frozen for the first five epochs, after which the final ConvNeXt stage was unfrozen and fine-tuned.

The transformer model used the pretrained UNI image encoder (ViT-L/16, 1,024-dimensional output; `MahmoodLab/UNI`, obtained via the `timm` library with layer-scale initialisation of 1 *×* 10^*−*5^ and dynamic image sizing), a model pretrained by self-supervised learning on 100 million histology tiles [38]. The class token was used as the image representation. The encoder was frozen for the first five epochs; thereafter, the final transformer block and final normalisation layer were unfrozen and fine-tuned, while all preceding blocks remained frozen.

GramMorph contained parallel UNI and ConvNeXt-Base branches operating on the same image. Each encoder produced a 1,024-dimensional feature vector, which was independently projected to a common 512-dimensional space by a learned block comprising layer normalisation, a linear layer, GELU activation, and dropout (p = 0.3). The two projected vectors were concatenated into a 1,024-dimensional fused representation and passed to the classification head. Both encoders were frozen initially while only the projection and classification layers were trained. After epoch 5 the final ConvNeXt stage was unfrozen, while the UNI encoder remained frozen throughout.

#### 2.3.2 Training

Models were trained by minimising a class-balanced cross-entropy loss. Per-class weights were calculated using the effective number of samples with *β* = 0.9999 [42] and were normalised to have a mean weight of one. Targeted oversampling by repeated sampling was applied to the training partition only. The yeast class was increased from 111 unique training images to 200 sampled training rows. Because augmentation was applied stochastically at image-loading time, repeated rows could produce different augmented views during training. Validation and test partitions were not oversampled. Models were optimised using AdamW with an initial learning rate of 1 *×* 10^*−*4^ and a weight decay of 1 *×* 10^*−*2^. A batch size of eight was used with gradient accumulation over two steps, giving an effective batch size of 16.

Training was performed using automatic mixed-precision arithmetic. The learning rate was annealed using cosine annealing with warm restarts, with an initial cycle length of eight epochs and a minimum learning rate of 1 *×* 10^*−*7^. Following the initial five-epoch warm-up period, the optimiser was rebuilt to apply architecture-specific discriminative learning rates to the newly trainable and previously trainable model components. Learning rates were 1*×* 10^*−*6^ for trainable ConvNeXt parameters, 1 *×* 10^*−*7^ for trainable UNI parameters, 1 *×* 10^*−*5^ for the GramMorph projection layers, and 2 *×* 10^*−*5^ for the classification head. The cosine-annealing schedule was then reinitialised with a cycle length of 20 epochs and a minimum learning rate of 1 *×* 10^*−*8^. Each model was trained for a maximum of 25 epochs. Early stopping was applied when validation macro F1 failed to improve by at least 1 *×* 10^*−*4^ for five consecutive epochs. The checkpoint achieving the highest validation macro F1 was retained for final evaluation. One unreadable validation record was replaced during loading by the next valid validation image; training and testing results were unaffected. All three architectures used the same internal data partitions, external adaptation subset, input dimensions, image transformations, batch size, gradient accumulation, maximum training duration, loss-weighting procedure, checkpoint selection criterion, and early-stopping rule. Architecture-specific fine-tuning schedules and discriminative learning rates were retained for ConvNeXt, UNI, and GramMorph.

### 2.4 External validation and domain adaptation

To assess generalisability, each model was assessed without external-domain training by evaluating each internal-only model on the locked external test set. Following this, a small external adaptation subset was added to the internal training data to test whether exposure to a small quantity of external domain images improved external performance. The 10% adaptation subset comprised 373 Gram-negative rods, 201 Gram-positive cocci in chains, 46 Gram-positive cocci in clusters, 113 Gram-positive rods, and 16 yeast patches. To establish whether additional external data produced further benefit, GramMorph was additionally trained using nested 15% and 20% subsets (Table 2). Internal-only and externally adapted models were trained and stored as separate checkpoints, and the locked external test set was used only for final evaluation.

### 2.5 Performance of binary classification

To allow for comparison with previously reported binary classification of Gram-reaction, predictions on the locked external test subset were aggregated into Gram-positive and Gram-negative. Yeasts were excluded from this secondary analysis, leaving 5,863 patches from 369 source images (2,881 Gram-positive and 2,982 Gram-negative patches); the 60 source images containing only yeast annotations were not represented. The binary Gram-positive score was obtained by summing the predicted probabilities of the three Gram-positive classes and renormalising across the four bacterial classes. Uncertainty was estimated using the same source-image cluster bootstrap as the five-class external analysis.

### 2.6 Performance evaluation and statistical analysis

Performance was assessed using overall accuracy, macro-averaged F1 score, weighted F1 score, macro-averaged one-versus-rest area under the receiver operating characteristic curve (AUROC), Cohen’s *κ*, and the multiclass Matthews correlation coefficient (MCC). Class-specific precision, recall, F1 score, and one-versus-rest AUROC were calculated for each morphology class. Macro F1 was the principal performance measure because it assigned equal weight to each class despite differences in class frequency. Confusion matrices were used to characterise patterns of misclassification. The architectural comparison evaluated ConvNeXt, UNI, and GramMorph on the unchanged internal test subset. External generalisability was assessed by applying internal-only models to the locked external test subset. The domain-adaptation analysis compared internal-only and externally adapted models on both the locked external test set and the unchanged internal test subset. Uncertainty was quantified using a percentile bootstrap 95% confidence interval (CI) based on 2,000 resamples. The internal test subset resampling was performed at the level of individual images. For the external dataset, where multiple patches originated from each source image, a cluster bootstrap was used. Source images were sampled with replacement using the source-image identifier, and the patches originating from the sampled source images were retained together. Architecture comparison used a paired bootstrap. Identical resampled image indices for the internal subset, or identical resampled image clusters for the external subset, were applied to each model. The confidence intervals were defined by the 2.5^th^ and 97.5^th^ percentiles of the resulting bootstrap distributions. Each comparison was summarised using point estimates and 95% CI.

### 2.7 Software and hardware environment

Model development, training, and evaluation were performed using Python 3.10.13 and PyTorch 2.7.1 with torchvision 0.22.1 and timm 1.0.25. Data handling and metric computation used NumPy 1.26.4, pandas 2.3.2, scikit-learn 1.3.2, and torchmetrics 1.8.2; image loading and augmentation used Pillow 10.0.0 and torchvision transforms. Figures were produced using matplotlib 3.10.6 and seaborn 0.13.2. Training was performed with CUDA 11.8 and cuDNN 9.1.0 on a workstation with an AMD Ryzen 7 7800X3D central processing unit, an NVIDIA GeForce RTX 4080 SUPER graphics processing unit, and 32 GB of DDR5 random-access memory operating at 5200 MT/s.

## 3 RESULTS

### 3.1 Internal architectural comparison

The internal held-out test subset (n = 1,100) demonstrated that all three architectures had high overall accuracy for classifying Gram-stain morphology. GramMorph achieved the strongest performance across every metric (Table 3). Macro F1 was 0.857 (95% CI, 0.804 to 0.901) for GramMorph, 0.802 (0.748 to 0.848) for ConvNeXt, and 0.795 (0.735 to 0.845) for UNI. Overall accuracy was 0.953 (0.939 to 0.965), 0.935 (0.921 to 0.950), and 0.922 (0.905 to 0.937), respectively. Cohen’s *κ* and MCC followed the same pattern. Macro AUROC was greater than 0.974 for all three architectures.

**Table 3:** Overall classification performance on the internal test subset (n = 1,100) before and after external domain adaptation. Values are point estimates with 95% percentile bootstrap confidence intervals (2,000 resamples).

| **Model** | **Macro F1** | **Accuracy** | **MCC** |
|---|---|---|---|
| *Internal-only training* |  |  |  |
| ConvNeXt | 0.802 (0.748–0.848) | 0.935 (0.921–0.950) | 0.900 (0.879–0.922) |
| UNI | 0.795 (0.735–0.845) | 0.922 (0.905–0.937) | 0.880 (0.856–0.903) |
| GramMorph | 0.857 (0.804–0.901) | 0.953 (0.939–0.965) | 0.927 (0.907–0.945) |
| *With external domain adaptation (10%)* |  |  |  |
| ConvNeXt | 0.798 (0.742–0.845) | 0.930 (0.915–0.945) | 0.892 (0.871–0.915) |
| UNI | 0.779 (0.720–0.832) | 0.924 (0.907–0.939) | 0.883 (0.859–0.906) |
| GramMorph | 0.859 (0.807–0.903) | 0.955 (0.941–0.966) | 0.930 (0.910–0.948) |
| *GramMorph with increasing adaptation fraction* |  |  |  |
| 15% | 0.867 (0.812–0.912) | 0.961 (0.949–0.972) | 0.939 (0.921–0.956) |
| 20% | 0.863 (0.812–0.906) | 0.961 (0.949–0.972) | 0.940 (0.921–0.956) |

A paired bootstrap quantified the differences between the architectures (Table 4). Relative to ConvNeXt, GramMorph improved macro F1 by 0.055 (95% CI, 0.008 to 0.101), accuracy by 0.017 (95% CI, 0.003 to 0.032), and MCC by 0.027 (0.004 to 0.049). Compared with UNI,

**Table 4:** Paired bootstrap comparisons between architectures on the internal test subset (internal-only models). Values are differences with 95% confidence intervals.

| **Comparison** | **Macro F1** | **Accuracy** | **MCC** |
|---|---|---|---|
| GramMorph − ConvNeXt | 0.055 (0.008–0.101) | 0.017 (0.003–0.032) | 0.027 (0.004–0.049) |
| GramMorph − UNI | 0.062 (0.015–0.114) | 0.031 (0.016–0.045) | 0.047 (0.025–0.069) |
| ConvNeXt − UNI | 0.007 (−0.052–0.069) | 0.014 (−0.003–0.031) | 0.020 (−0.005–0.047) |

GramMorph improved macro F1 by 0.062 (0.015 to 0.114), accuracy by 0.031 (0.016 to 0.045), and MCC by 0.047 (0.025 to 0.069). All CIs for the GramMorph comparisons excluded zero. The two standalone architectures remained comparable (macro F1 difference, 0.007; 95% CI, *−* 0.052 to 0.069).

Per-class results for GramMorph are presented in Table 5. Classification was most accurate for the three commonest classes (F1 ≥ 0.901), and lower for the two rarest classes, yeasts (F1 0.710) and GPR (F1 0.719), for which the CIs were correspondingly wide. The largest cross-model differences occurred in the rarer classes: Gram-positive rod F1 ranged from 0.608 (ConvNeXt) to 0.719 (GramMorph), and yeast F1 from **0.593** (UNI) to 0.710 (GramMorph). Across all three architectures, the confusion matrices (Figure 3) show that misclassification was concentrated in the rarer classes. GPR were most often misclassified as GPC-Ch, and yeasts as GPC-Cl. Confusion between GPC-Ch and GPC-Cl was infrequent for all architectures. GramMorph produced the fewest off-diagonal errors (52, compared with 71 for ConvNeXt and 86 for UNI).

**Table 5:** Per-class performance of the internal-only GramMorph model on the internal test subset. Test-set support (n) is shown in parentheses.

| **Morphology class (n)** | **Precision** | **Recall** | **F1** |
|---|---|---|---|
| Gram-negative rods (395) | 0.992 (0.982–1.000) | 0.962 (0.942–0.979) | 0.977 (0.965–0.987) |
| GPC in chains (148) | 0.878 (0.825–0.929) | 0.926 (0.880–0.963) | 0.901 (0.863–0.935) |
| GPC in clusters (503) | 0.986 (0.975–0.994) | 0.970 (0.955–0.984) | 0.978 (0.968–0.987) |
| Gram-positive rods (41) | 0.667 (0.528–0.793) | 0.780 (0.644–0.902) | 0.719 (0.605–0.816) |
| Yeasts (13) | 0.611 (0.364–0.834) | 0.846 (0.632–1.000) | 0.710 (0.483–0.878) |

**Figure 3:**
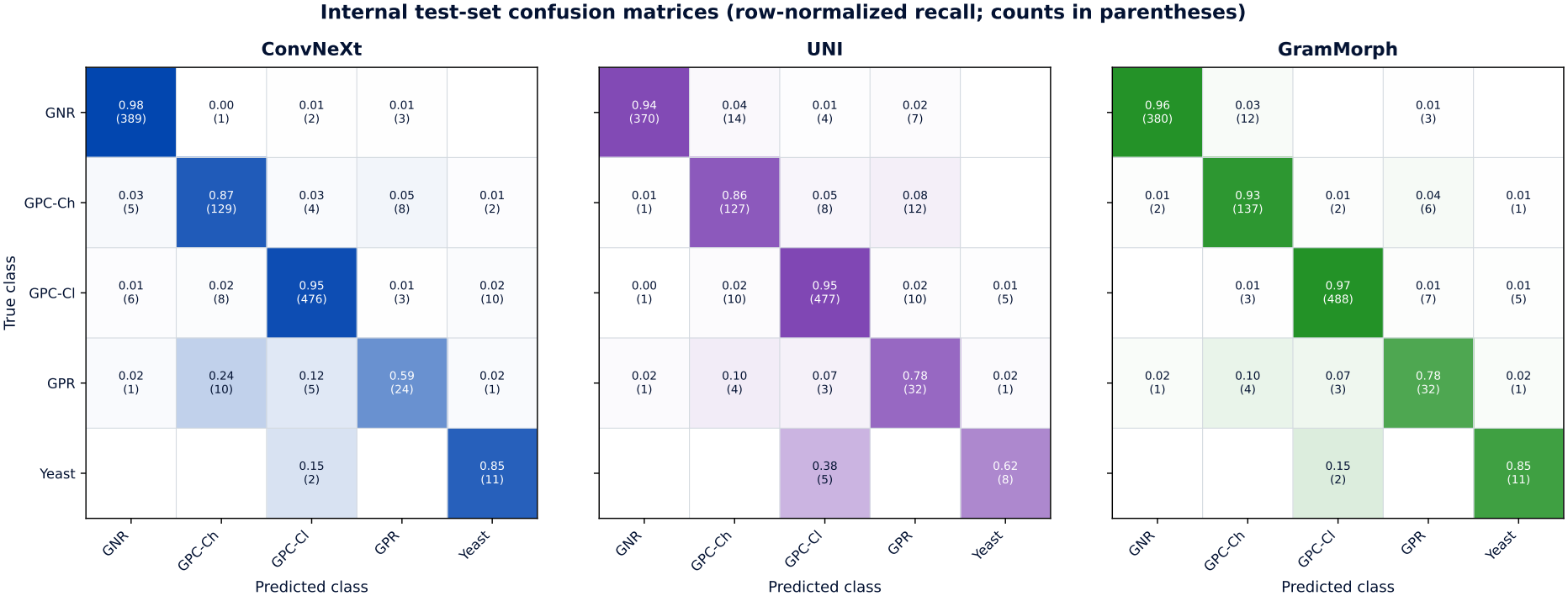
Row-normalised confusion matrices for ConvNeXt, UNI, and GramMorph on the internal dataset. Cells show the proportion of each true class assigned to each predicted class, with raw counts in parentheses. GNR, Gram-negative rods; GPC-Ch, Gram-positive cocci in chains; GPC-Cl, Gram-positive cocci in clusters; GPR, Gram-positive rods.

### 3.2 Effect of external adaptation on internal performance

The models were retrained with the 10% external adaptation subset and re-evaluated on the unchanged internal test subset. For GramMorph, macro F1 was 0.859 (95% CI, 0.807 to 0.903) after adaptation compared with 0.857 (0.804 to 0.901) before. Likewise, accuracy was unchanged at 0.955 (0.941 to 0.966) versus 0.953 (0.939 to 0.965) with corresponding results for the standalone models presented in Table 3.

### 3.3 External performance before adaptation

External performance was assessed on the locked external test subset (5,989 patches from 429 source images). Performance across all three internal-only models was substantially lower on the external data than on the internal test subset (Table 6). Macro F1 was 0.188 (95% CI, 0.155 to 0.219) for ConvNeXt, 0.163 (0.132 to 0.197) for GramMorph, and 0.127 (0.097 to 0.160) for UNI. Corresponding accuracies were 0.307, 0.228, and 0.145. The models were not clearly distinguishable in this context. The difference between ConvNeXt and GramMorph was 0.025 (95% CI, *−*0.002 to 0.049). Performance collapsed toward particular classes: GramMorph per-class F1 was 0.418 for GNR but 0.104 for GPC-Ch, 0.049 for yeasts, and 0.000 for GPR.

**Table 6:**
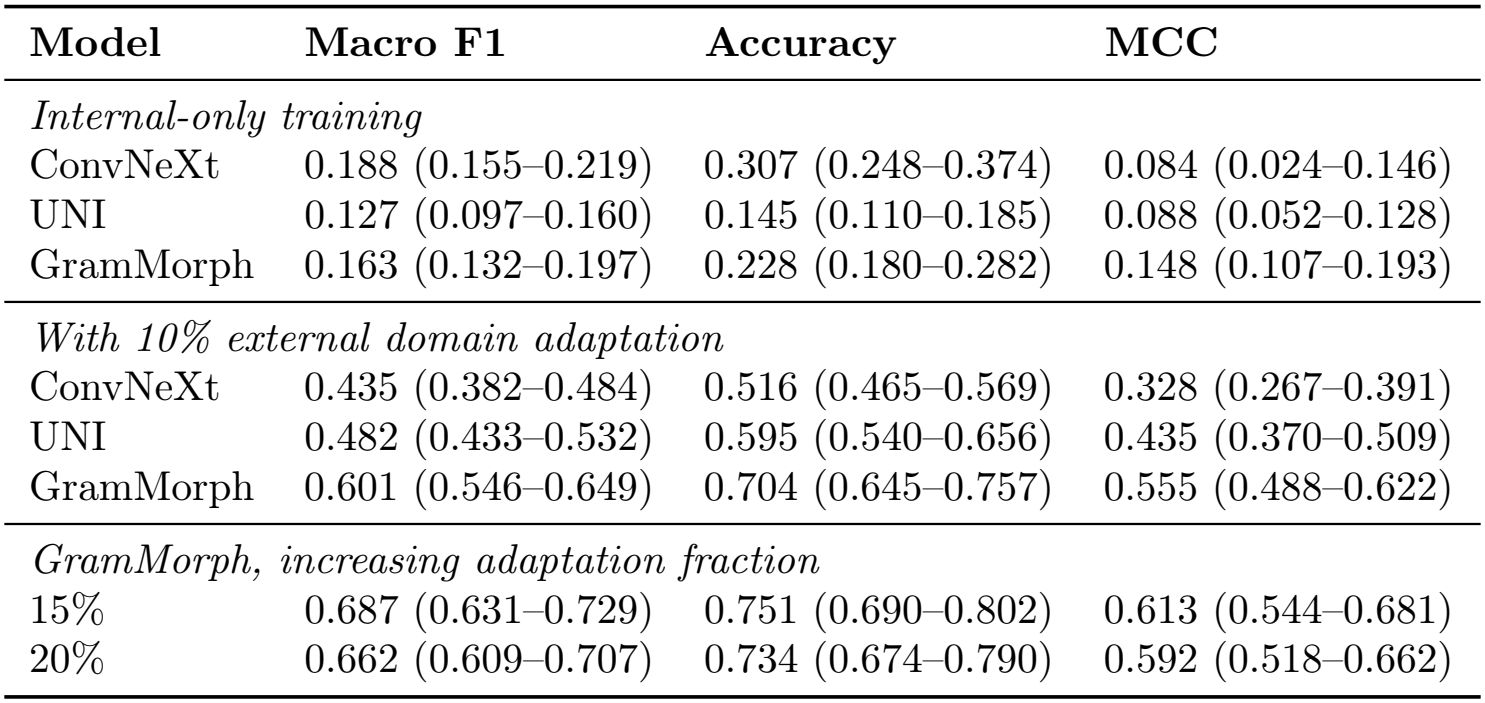
Overall classification performance on the locked external test subset (5,989 patches from 429 source images).

### 3.4 External performance after adaptation

The additional 10% external adaptation subset increased external performance for every architecture (Table 6). Macro F1 increased to 0.601 (95% CI, 0.546 to 0.649) for GramMorph, 0.482 (0.433 to 0.532) for UNI, and 0.435 (0.382 to 0.484) for ConvNeXt, with accuracies of 0.704, 0.595, and 0.516. For GramMorph, the improvement in macro F1 was 0.438 (95% CI, 0.385 to 0.485). After adaptation GramMorph exceeded both standalone models by 0.166 (95% CI, 0.119 to 0.208) relative to ConvNeXt and 0.119 (95% CI, 0.079 to 0.150) for UNI. Improvement was seen across all classes but most prominently in GPR, for which GramMorph’s F1 increased from 0.000 to 0.658.

### 3.5 Effect of adaptation subset size

To establish if including additional external data during training provided additional benefit, GramMorph was retrained using nested adaptation subsets with 15% and 20% of each external class and evaluated on the same locked test set. External macro F1 increased from 0.601 (95% CI, 0.546 to 0.649) at 10% to 0.687 (0.631 to 0.729) at 15%, a difference of 0.086 (95% CI, 0.058 to 0.112). Increasing the adaptation fraction to 20% did not improve performance (0.662; 95% CI, 0.609 to 0.707), with a difference from 15% of 0.025 (95% CI, *−*0.0003 to 0.046). The 15% fraction achieved higher external accuracy compared to 20%. Internal performance was preserved at every adaptation fraction (Table 3).

### 3.6 Binary Gram-reaction analysis

When predictions were aggregated into binary classes, the internal-only GramMorph achieved an accuracy of 0.622 (95% CI, 0.555 to 0.689) and an AUROC of 0.746 (0.693 to 0.798), compared with 0.548 and 0.579 for ConvNeXt and 0.537 and 0.713 for UNI (Table 7). The internal-only GramMorph correctly classified 89.7% of Gram-positive patches but only 35.6% of Gram-negative patches. After 10% adaptation, GramMorph binary accuracy increased to 0.811 (0.769 to 0.852) and AUROC to 0.898 (0.859 to 0.933).

**Table 7:**
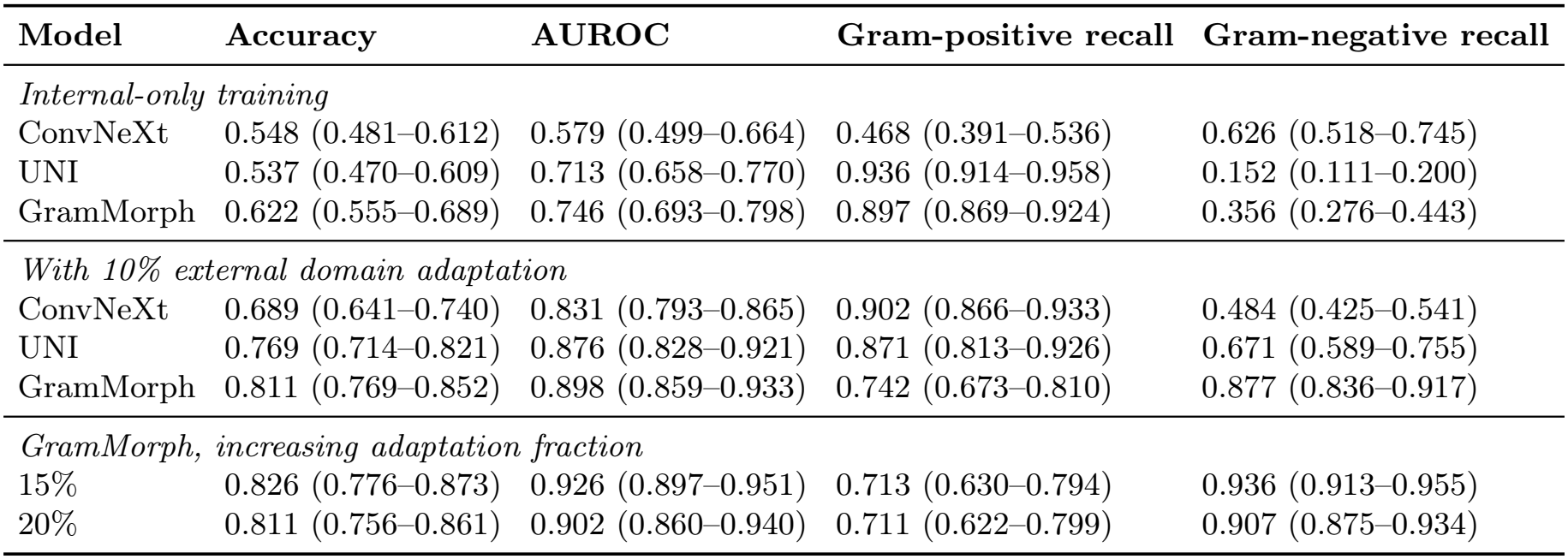
Binary Gram-reaction performance on the locked external test subset (5,863 patches from 369 source images; yeasts excluded). Values are point estimates with 95% confidence intervals from a source-image cluster bootstrap (2,000 resamples).

## 4 DISCUSSION

This study compared GramMorph to its standalone architectures for classifying Gram-stain images from PBCs. GramMorph achieved the highest performance on the internal dataset (macro F1, 0.857; accuracy, 0.953), exceeding both standalone architectures. Combining transformer and convolution-derived representations was more effective than either alone. To our knowledge, this is the first study to evaluate feature-level fusion of a convolutional encoder with a histopathology-pretrained transformer for Gram-stain classification.

Previous studies established the feasibility of automated Gram-stain interpretation but were limited in scope. Smith et al. applied Inception-v3 to PBC Gram stains, excluding yeast, GPR, and polymicrobial cultures [16]. Walter et al. reported performance comparable to that of Smith et al. using a VGG16 architecture, excluding Gram-negative cocci and polymicrobial growth [30]. More recent studies favour the use of transformers, with Kim et al. finding ViTs outperformed CNN architectures on cropped Gram-stain images [39]. McMahon et al. reported that a large-scale ViT outperformed a CNN comparator on WSI classification [14]. This study expands this evidence in two ways: it evaluates all three architectural approaches under matched conditions, and it retains the clinically relevant rare classes that most previous authors excluded, yeast and GPR.

Unlike the previous studies, the standalone transformer did not outperform the CNN; UNI and ConvNeXt were not distinguishable on any metric (Table 4). This is likely attributable to ConvNeXt using a modernised ResNet architecture with components adopted from ViTs, which performs comparably to them on natural-image benchmarks [43]. In contrast, earlier Gram-stain studies used older architectures such as Inception-v3, VGG16, and ResNet [16, 30, 14], likely resulting in poorer CNN performance. Kim et al. included ConvNeXt, but on only a binary classification task [39].

The complementarity of the two encoders likely reflects the visual basis of Gram-stain interpretation. Size, shape, stain intensity, and edge definition are visible within individual organisms, but other features, such as overall morphology (cocci in chains versus clusters), depend on the wider field. CNNs build features from local receptive fields that widen with depth, whereas self-attention directly relates distant image regions [32, 44]. Consistent with this, the standalone architectures made different errors (Figure 3): ConvNeXt misclassified GPR as GPC-Ch, and UNI more often misclassified yeast as GPC-Cl. GramMorph matched the better standalone model for both error types, although it retained UNI’s misclassification of some GNR as GPC-Ch. Feature fusion has similarly improved performance in histopathology (gastric cancer subtyping and brain tumour-grading) [24, 25], and other medical image tasks [45, 46].

Performance was class dependent. On the internal dataset, GramMorph performed strongly for GNR, GPC-Cl, and GPC-Ch, and less well for GPR (F1 0.719) and yeasts (F1 0.710), the two least represented classes. Lower performance in less frequent classes is consistent with previous work. McMahon et al. observed a sensitivity of 0.540 for GPR compared with 0.945 for GPC-Cl, attributing the difference partly to limited class representation [14]. However, class size alone is unlikely to explain this. The GPR class combines morphologically diverse genera, which typically include *Bacillus, Clostridium, Corynebacterium, Cutibacterium*, and *Listeria*. These genera vary in length, width, arrangement, and staining intensity, and may appear coccoid or Gram-variable. Oversampling increased how often minority classes were presented during training but introduced no additional technical or biological variation, so additional independent GPR and yeast images are likely to be of greater value than further duplication.

Confusion between chains and clusters was infrequent for all architectures (Figure 3). Short rods in a linear arrangement share colour and arrangement with GPC-Ch, which may be difficult to resolve at the models’ input resolution, and small or overlapping budding yeasts may resemble GPC-Cl. Approaches that preserve native resolution, such as tile-based classification with multiple-instance aggregation, or that model Gram reaction, cell arrangement, and shape hierarchically, may better capture distinguishing features.

The principal limitation identified was the performance reduction under external domain shift. When applied to the locked external dataset without external-domain training, GramMorph achieved an accuracy of 0.228 and a macro F1 score of 0.163. All three architectures performed poorly without exposure to the external domain. Baseline predictions were concentrated in a few classes. GramMorph failed to correctly classify any external GPR, resulting in a GPR F1 of 0.000. The advantage of GramMorph became more apparent after adaptation, suggesting that feature fusion improved the capacity to learn from the small quantity of external data.

The external results were substantially lower than the external performance reported for GramViT, which reached accuracies of 0.898 and 0.926 without fine-tuning [14]. Those evaluations, however, used binary classification between Gram-negative and Gram-positive, whereas the presented task retained the five morphology classes on organism-centred patches and required discrimination of cellular morphology in addition to Gram reaction. When the present predictions were collapsed into binary Gram reaction, the internal-only GramMorph achieved an external accuracy of 0.622 and an AUROC of 0.746. After 10% adaptation, binary accuracy increased to 0.811 and AUROC to 0.898 (Table 7). These values are below those reported for GramViT, although the differences in dataset, image composition, and preprocessing preclude a direct comparison.

Differences in image composition between internal and external datasets have likely contributed to the domain shift.

The datasets differed in field of view and image-generation procedure. Internal images consisted of complete 1,600 × 1,200-pixel microscope fields, selected by laboratory scientists during routine diagnostic work, which were resized and centre-cropped to 320 *×*320 pixels. External images were 640*×* 640-pixel organism-centred patches extracted from 5,472 *×* 3,648-pixel microscopy images using bounding-box annotations. These differences altered organism scale, density, positioning, and surrounding background, which may have contributed to the observed domain shift.

Limited external-domain adaptation substantially improved performance. Adding 749 external patches to the internal training data increased external accuracy to 0.704 and macro F1 to 0.601, with improvement across all classes. Internal performance was unchanged (macro F1, 0.859 after adaptation versus 0.857 before; accuracy, 0.955 versus 0.953) and remained stable at the 15% and 20% fractions (Table 3). The internal-only model had learned key morphological features but required exposure to external characteristics. Increasing the adaptation subset to 15% improved macro F1 further to 0.687. Increasing the fraction further to 20% conferred no additional improvement. These findings support the need for local validation before deployment, and suggest that a modest, bounded quantity of local data may be sufficient for site-specific adaptation.

Counterstain choice is an important source of variation that has received little attention in the literature. The counterstain alters background appearance and the visibility of intracellular organisms and GNR, yet few studies report their staining protocol [16, 30, 14]. Smith et al. reported background misclassification as the commonest error, to which staining method is a plausible contributor. The internal dataset was prepared manually using Sandiford’s counterstain, whereas the external dataset used an automated system (PREVI Color Gram, bioMérieux) with safranin. Reagent contact times, particularly during decolourisation, vary between laboratories and between manual and automated methods, affecting the Gram reaction. These differences likely contributed to the observed domain shift, although their independent effects could not be separated from differences in imaging and patch generation. The external images contained more visible staining artefacts and background variation. Safranin produces a pink background that can make gracile GNR difficult to identify [47, 48]. The UK Standards for Microbiology Investigations (SMI) TP39 (Staining procedures) and S12 (Sepsis and systemic or disseminated infections) recommended Sandiford counterstain to improve the visibility of Gram-negative organisms [49, 50]. Consistent with this, when predictions were collapsed to a binary classification, the internal-only GramMorph correctly classified 89.7% of external Gram-positive patches but only 35.6% of Gram-negative patches (Table 7), as would be expected if the counterstain obscured the colour cues that distinguish Gram reaction. Differences in colour balance, illumination, imaging equipment, and focus may each have altered the feature distribution, and technical variation between laboratories is a recognised obstacle to transferring Gram-stain classification models [9, 14].

Performance remained class dependent after adaptation. GNR achieved the highest external F1 score (0.821 at 10%), whereas yeast remained the least reliable (0.317 at 10%, improving to 0.580 at 15%). Only 16 external yeast patches were available for adaptation, which could not represent the morphological range of yeast cells, including budding, staining, and density. Class-balanced training was intended to reduce optimisation bias toward common categories, but this cannot compensate for absent morphological diversity [42]. Future data collection should focus on under-represented examples of yeast and GPR rather than expanding the well-represented GNR.

Several limitations should be acknowledged. The internal images originated from a single laboratory, with a consistent standard operating procedure for staining and imaging technique. This restricts the technical diversity represented during training. The dataset remained imbalanced, despite oversampling, and, as discussed above, oversampling does not introduce additional morphological diversity. Although each internal image represented a separate specimen, the retrospective dataset likely contained repeated patients or closely related episodes that could not be identified. External evaluation was patch-based, and patches from the same source image are not statistically independent; grouping by source image prevented overlap between adaptation and test subsets. Finally, only one external dataset was available, and multicentre validation is required to establish robustness across counterstains, staining technique, microscopes, operators, cameras, and patient populations. Polymicrobial cultures and Gram-negative cocci were excluded here and warrant inclusion in future work.

GramMorph’s intended clinical role is as an automated second reader of PBC Gram stains, reducing the requirement for manual second checks by directing review to discordant or low-confidence interpretations. This study was not designed to evaluate this clinical application; rather, it provides proof-of-concept that fusing convolutional and transformer-derived features produces a more accurate Gram-stain classifier than either alone. However, high internal performance did not ensure generalisability to an external image domain. A small, class-stratified external subset improved performance on the external dataset while preserving internal performance, suggesting that site-specific adaptation is a practical route to deployment in a laboratory whose imaging methodology and staining technique differ from the model’s development setting. Prospective multicentre evaluation incorporating morphologically heterogeneous and rare classes, with transparent reporting of counterstain method, is required before deployment into routine practice.

## 5 ACKNOWLEDGMENTS

The authors thank University Hospitals Tees Pathology and the scientists whose acquisition of Gram-stain images made this study possible. We acknowledge their continued expertise and contribution to the diagnostic microbiology service.

## 7 AUTHOR CONTRIBUTIONS

William Roach: data curation, methodology, software, formal analysis, writing the original draft. Christopher Lawrence: supervisory oversight and proofreading. Magnus Rattray: supervisory oversight. Sokratia Georgaka: supervisory oversight, proofreading, aided with design of methodology. Victoria McCune: supervisory oversight, proofreading, founded the Gram stain database, provided microbiology specialist opinion.

## 8 DATA AVAILABILITY STATEMENT

The full code base used for data preparation, model training, and evaluation is publicly available at https://github.com/wroach132/gram-morph.

The internal PBC Gram-stain image dataset cannot be made publicly available because it was derived from routine clinical diagnostic material and is subject to NHS information-governance requirements. The anonymised images (n = 10,995), with morphology labels and data-partition assignments, have been made available to the editor and reviewers through a confidential private link.

The external Gram-stain dataset is publicly available and was obtained from the original publication (https://doi.org/10.1038/s41597-026-06651-3). It is distributed under a Creative Commons Attribution-NonCommercial-NoDerivatives licence (CC BY-NC-ND).

## 9 ETHICS APPROVAL

The study used microbiological data and anonymised images collected during routine diagnostic care. No additional specimens were collected, and patient management was not altered. The study was conducted under research ethics approval (IRAS project ID 365521). Data was de-identified before model development and processed in accordance with NHS information-governance requirements.

